# Divergent Thermal Responses of Gulf Oyster-Associated *Vibrio* and Their Susceptibility to Bacterial Predation

**DOI:** 10.64898/2026.12.21.775955

**Authors:** Abigail Qi, Sashika D. Warnasuriya, Manzar Abbas

**Affiliations:** Department of Environmental Sciences, College of the Coast and Environment, Louisiana State University, Baton Rouge, LA, 70803, USA

**Keywords:** *Vibrio vulnificus*, *Vibrio parahaemolyticus*, oysters, thermal growth, coastal warming, bacterial predation, biological control

## Abstract

Oyster-associated *Vibrio* species pose seafood safety concerns, particularly as coastal waters warm. This study investigated variation in thermal growth responses among *Vibrio* isolates recovered from Gulf oysters and their susceptibility to Bdellovibrio and like organisms (BALOs). Adult oysters were collected from Grand Isle, Louisiana, *Vibrio* abundance was quantified using TCBS agar, and 54 isolates were preliminarily identified by 16S rDNA sequencing. Species-specific PCR of 13 selected strains confirmed two *V. vulnificus*, three *V. parahaemolyticus*, and eight negatives for both species. Thermal growth responses were evaluated using optical density (OD₆₀₀) and viable bacterial counts, and eight isolates were assessed for their responses to BALO strain Vp4. Mean *Vibrio* abundance was 1.43 × 10⁴ CFU g⁻¹, and 39% of isolates were preliminarily identified as *V. vulnificus*. The five PCR-positive strains showed a stronger growth response to increasing temperature than the eight PCR-negative strains (temperature × group interaction, *P* < 0.001), with a 2.1-fold higher mean ΔOD_600_ at 35 °C. CFU measurements in a subset of three PCR-confirmed strains also indicated greater growth at 30-35 °C than at 15-20 °C, consistent with the OD_600_ measurements. Vp4 treatment significantly reduced OD_600_ in six of eight isolates (p < 0.01 for each), including both *V. vulnificus* strains, by up to 73%. These findings highlight isolate-level variation in thermal growth responses and susceptibility to bacterial predation, providing insights relevant to seafood safety and the potential application of BALOs for biological control in oyster-producing ecosystems.

**IMPORTANCE:** Understanding how oyster-associated *Vibrio* respond to environmental change is important for assessing seafood safety in coastal regions. Differences in thermal growth responses among individual isolates may provide insights beyond those obtained from measurements of total *Vibrio* abundance. This study investigates such variability among *Vibrio* isolates recovered from Louisiana oysters and evaluates their responses to a naturally occurring bacterial predator. The findings highlight the importance of considering isolate-level differences in *Vibrio* ecology and support further investigation of bacterial predation as a potential biological control approach in oyster-producing ecosystems.

## 1. INTRODUCTION

Pathogenic *Vibrio* species are an ongoing food safety concern in oysters harvested from the Gulf of Mexico. Oyster harvesting is an important part of the northern Gulf’s coastal economy, particularly in Louisiana, where the industry provides income for coastal communities and has a long history dating back to the 1800s (Louisiana Department of Wildlife and Fisheries, 2016). Because oysters are filter feeders, they can concentrate naturally occurring bacteria from surrounding waters, including human-pathogenic *Vibrio* species, to levels that increase infection risk in consumers (Froelich and Noble, 2016). Among these bacteria, *V. vulnificus* and *V. parahaemolyticus* are particularly important from a public health perspective. While *V. vulnificus* can cause severe wound infections and life-threatening septicemia, *V. parahaemolyticus* is primarily associated with gastroenteritis following the consumption of contaminated seafood (Oliver, 2005; Jones and Oliver, 2009; Froelich and Noble, 2016). The public health concern was highlighted in July 2025, when Louisiana reported an unusually high number of *V. vulnificus* infections and deaths compared with previous years, Although most reported cases involved wound or seawater exposure (Louisiana Department of Health, 2025).,

The abundance of *Vibrio* in estuarine and coastal systems is strongly influenced by environmental conditions, especially water temperature. Field studies have shown that *Vibrio* abundance in oysters generally increases during warmer months, although the relationship between temperature and the relative abundance of potentially pathogenic strains can vary (DePaola et al., 2003; Parveen et al., 2008). In the Gulf region, these bacteria are typically most abundant from late spring through early fall, when elevated water temperatures support bacterial growth and persistence (DePaola et al., 2003; Froelich and Noble, 2016). This temperature dependence underlies existing seafood safety management strategies, including time-to-refrigeration requirements outlined in the National Shellfish Sanitation Program (U.S. Food and Drug Administration, 2023). Even with these measures, *Vibrio*-associated illness linked to Gulf oysters remains a concern, particularly during warmer months.

Concern over warming-related *Vibrio* risk has grown as coastal waters warm and conditions favorable to these bacteria may persist for longer periods. On a broader geographic scale, ocean warming has been linked to the emergence of *Vibrio*-associated disease in regions where such infections were once uncommon, indicating that temperature-sensitive marine pathogens can respond to changing environmental conditions (Baker-Austin et al., 2013). In the Gulf of Mexico, where summer water temperatures are already high, additional warming could further increase pathogen abundance or change the composition of oyster-associated *Vibrio* communities. Although the relationship between temperature and *Vibrio* abundance is well established, less is known about whether increasing temperature favors certain species or strains over others. This distinction is important because total *Vibrio* abundance alone may not adequately reflect the abundance of species associated with human disease.

Ocean warming has raised concerns regarding the distribution and abundance of *Vibrio* species and their associated public health risks (Baker-Austin et al., 2013). Although temperature is a major environmental determinant of *Vibrio* abundance, thermal growth responses vary among species and even among closely related strains (Yung et al., 2015; Sheikh et al., 2022; Wan et al., 2025). In the northern Gulf of Mexico, temperature has been strongly associated with the abundance of *V. vulnificus* and *V. parahaemolyticus* in coastal environments (Johnson et al., 2010). Such differences may contribute to changes in the composition of *Vibrio* communities under changing environmental conditions. Jesser and Noble (2018) demonstrated that individual *Vibrio* species respond differently to changing environmental conditions, suggesting that increases in total *Vibrio* abundance may not accurately reflect changes in the abundance of species associated with human disease. Such differences are particularly relevant to seafood safety because the health risks associated with oysters depend on the presence and abundance of species associated with human disease. Therefore, understanding differences in thermal growth responses among oyster-associated *Vibrio* isolates, particularly *V. vulnificus* and *V. parahaemolyticus*, may provide additional insights into the potential implications of coastal warming for seafood safety.

In addition to understanding how temperature influences the *Vibrio* populations in oyster, identifying potential biological approaches to control *vibrio* in oyster. Bdellovibrio and like organisms (BALOs) are naturally occurring predatory bacteria that prey upon Gram-negative bacteria and have received increasing attention for their potential applications in bacterial control without relying on chemical disinfectants or antibiotics (Bratanis et al., 2020). Previous studies have demonstrated their predatory activity against *Vibrio* species, although susceptibility can vary among predator-prey combinations (Richards et al., 2012, 2023). Their effectiveness against *Vibrio* strains isolated from Gulf oysters requires further investigation.

The study tested two hypotheses. First, increasing temperature was expected to have a greater positive effect on the growth of oyster-associated *V. vulnificus* and *V. parahaemolyticus* strains than on strains negative for both species (H1). Second, BALOs were expected to suppress the growth of oyster-associated *Vibrio* strains in controlled predator-prey assays, supporting their potential use as a biological control approach (H2).

The present study investigated thermal growth responses and susceptibility to bacterial predation among *Vibrio* isolates recovered from oysters in Grand Isle, Louisiana. We hypothesized that (i) oyster-associated *V. vulnificus* and *V. parahaemolyticus* isolates would exhibit stronger thermal growth responses than isolates negative for both species (H1) and (ii) treatment with a locally isolated BALO strain would suppress oyster-associated *Vibrio* (H2). Together, these investigations provide insights into isolate-level variability in oyster-associated *Vibrio* and its implications for seafood safety and potential biological control.

## 2. MATERIALS AND METHODS

### 2.1. Experimental Design

To test our two hypotheses, we collected Gulf oysters and processed the samples to enumerate and isolate *Vibrio*. The isolates were then identified by molecular methods, and selected strains were used in temperature-dependent growth experiments (H1) and BALO predator-prey assays (H2). Figure 1 shows the overall experimental design.

**Figure 1.**
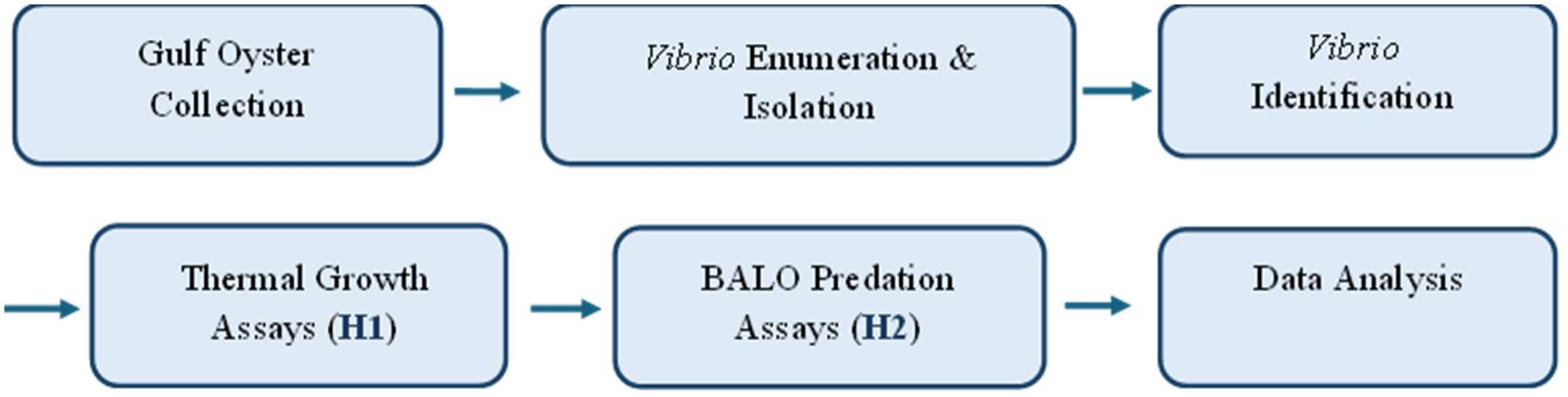
Overview of the experimental workflow from oyster collection through growth and predation assays to data analysis.

### 2.2. Oyster Sample Collection, *Vibrio* Enumeration and Isolation

Twelve adult (two-year-old) oysters were collected from the Louisiana Sea Grant Oyster Research Lab’s oyster farm in Grand Isle, Louisiana, in August 2025. They were brought back to the laboratory using a cooler with blue ice packs. The oysters were shucked, pooled, and homogenized at high speed for 90 s. For the initial dilution, 50 g of homogenate was diluted to a total volume of 500 mL with phosphate-buffered saline (PBS) and homogenized at high speed for 90 s. Subsequent serial dilutions were prepared on a volume basis using PBS.

For each dilution, 50 mL of diluted homogenate was filtered through a 0.45 µm membrane filter, with three replicate filters prepared per dilution. The filters were placed on thiosulfate-citrate-bile salts-sucrose (TCBS) agar plates and incubated at 37°C for 24 h. Plates with well-separated colonies were used for counting presumptive *Vibrio* colonies. Presumptive *Vibrio* concentrations were calculated from colony counts and the corresponding dilution factors and expressed as colony-forming units per gram of oyster (CFU/g). Individual colonies were selected from plates containing about 20 to 30 colonies and transferred to seawater yeast extract (SWYE) agar plates. The isolates were streaked three successive times on fresh SWYE agar plates to obtain pure cultures for subsequent experiments. The purified isolates were stored in 20% glycerol at −80°C.

### 2.3. Preliminary Identification of *Vibrio* Isolates by 16S rRNA Gene Sequencing

A total of 54 presumptive *Vibrio* isolates were analyzed by 16S rRNA gene sequencing for preliminary identification. DNA templates were prepared by transferring a small amount of bacterial culture grown on SWYE into 20 µL of PCR-grade water and heating at 98 ℃ for 10 min to release DNA from the bacterial cells. The heat-treated samples were used directly as PCR templates. The 16S rRNA gene was amplified using universal bacterial primers 27F and 533R. Each PCR reaction contained a total volume of 25 µL, as shown in Table S1. A previously confirmed *Vibrio* strain was used as a positive control, and a reaction without template DNA was used as a negative control. PCR was performed using the conditions listed in Table S2.

PCR products were separated on 1.5 % agarose gel that were prepared in 1× sodium borate (SB) buffer and stained with ethidium bromide. Electrophoresis was performed at 500 V for 20 min, and the DNA bands were visualized under UV light using a gel documentation system. The PCR products were sent to the Louisiana State University Genomic Core Laboratory for 16S rRNA gene sequencing. The resulting sequences were analyzed using the NCBI Basic Local Alignment Search Tool (BLAST) for preliminary identification of the isolates.

### 2.4. Species-Specific PCR Confirmation of *Vibrio* Isolates

Based on the preliminary identification by partial 16S rRNA gene sequencing, we selected 13 isolates representing different *Vibrio* species for further experiments. All 13 isolates were screened for *V. vulnificus* and *V. parahaemolyticus* using pentaplex PCR as described by Bhattacharyya and Hou (2013). Previously characterized *V. vulnificus* and *V. parahaemolyticus* strains positive for the target genetic markers were used as positive controls. DNA templates were prepared using the same procedure described in Section 2.3.

The pentaplex PCR assay targeted five genetic markers, *vvhA* and *viuB* for *V. vulnificus* and *tlh*, *tdh*, and *trh* for *V. parahaemolyticus*. Species confirmation in the present study was based on the detection of the species-specific markers *vvhA* and *tlh*, respectively. Primer sequences, reaction composition, and amplification conditions followed Bhattacharyya and Hou (2013).

PCR amplification was performed using a GeneAmp PCR System 9700 thermal cycler (Applied Biosystems). PCR products were separated by agarose gel electrophoresis using a 100 bp DNA ladder as a molecular size marker. The DNA bands were visualized using a Bio-Rad EZ imaging system.

### 2.5. Temperature-Dependent Growth Assays

SWYE medium was prepared using 10.0 g of Bacto Peptone, 3.0 g of yeast extract, and 15.0 g of agar in 1 L of filtered seawater collected from the Grand Isle facility. Liquid SWYE medium was prepared using the same composition without agar.

A preliminary growth-curve experiment was conducted to determine an appropriate incubation period for the temperature-dependent growth assays. The 13 selected *Vibrio* isolates were incubated in SWYE medium at room temperature for 24 h, with growth monitored by measuring optical density at 600 nm (OD_600_) every 2 h. Growth curves were generated for each isolate to identify the logarithmic growth phase. Based on these results, a 16 h incubation period was selected for the subsequent thermal growth experiments.

For the thermal growth assays, the 13 oyster-associated *Vibrio* isolates were revived from −80 °C frozen stocks on SWYE agar plates. The strains were streaked onto fresh SWYE agar plates and incubated at 30 °C for 16–20 h to obtain separated colonies. Using a sterile loop, a single colony was picked and transferred into a sterile 15 mL culture tube containing 5 mL of liquid SWYE medium and vortexed. The cultures were tested in biological triplicate at 15, 20, 25, 30, and 35 °C for 16 h in a shaking incubator at 110 rpm (Forma Orbital Shaker, Model 440, Thermo Electron Corporation). At 0 h and 16 h, a 200 µL aliquot was collected from each tube, and OD_600_ was measured using an AccuScan FC microplate photometer (Type 357, Thermo Fisher Scientific). Growth was calculated as the change in optical density (ΔOD_600_) by subtracting the initial OD_600_ from the OD_600_ measured after 16 h of incubation.

Viable bacterial counts were also determined for the two *V. vulnificus* strains (OM-25 and OM-28) and one *V. parahaemolyticus* strain (OM-34) at 0 h and 16 h of incubation. Briefly, a 100 µL aliquot was collected from each culture tube at each sampling time and serially diluted using autoclaved seawater. A 100 µL volume of each selected dilution was spread onto SWYE agar plates and incubated at 30 °C for 24–48 h, after which colonies were counted. Bacterial abundance was expressed as colony-forming units per milliliter (CFU/mL).

### 2.6. BALO Predator-Prey Assays

Eight oyster-associated *Vibrio* isolates were selected to evaluate their susceptibility to predation by BALO strain Vp4, which had previously been isolated from Gulf coastal waters (Qi, 2025). The Vp4 culture was maintained in the laboratory in seawater with its prey on a shaker. The frozen *Vibrio* cultures stored at −80 °C were revived on SWYE agar plates and incubated at 30 °C overnight. After revival, four loopfuls of bacteria from each culture were spread evenly onto fresh SWYE agar plates to prepare bacterial lawns. The plates were incubated at 30 °C for 16 h to obtain prey cells for the predation experiments.

The *Vibrio* prey cells were harvested by adding 5 mL of seawater to each plate. After approximately 5 to 10 min, the bacterial lawns were scraped using an L-shaped spreader, and the resulting suspensions were transferred into tubes and vortexed. For each *Vibrio* strain, three BALO-treated cultures and three untreated controls were prepared in 50 mL culture tubes. Each tube initially contained 20 mL of autoclaved seawater, followed by 500 µL of the corresponding *Vibrio* suspension. The treatment tubes received 1 mL of BALO strain Vp4 suspension, while the control tubes received 1 mL of autoclaved seawater. The initial OD_600_ was adjusted to approximately 0.7 across strains and replicates.

The cultures were incubated for 3 days at room temperature (approximately 22 to 25 °C) on a shaker at 110 rpm, with the tube caps loosely closed to allow oxygen exchange. OD_600_ was measured every 12 h using a spectrophotometer blanked with seawater. For each *Vibrio* strain, OD_600_ values from the BALO-treated cultures were compared with those from the corresponding untreated controls to evaluate the effect of BALO treatment.

### 2.7. Data Analysis

The thermal growth and BALO predation experiments were performed in biological triplicate using three independent cultures per condition. For the thermal experiment, growth response (ΔOD_600_) was calculated by subtracting the initial OD_600_ from the OD_600_ measured after 16 h. The three biological replicate values were averaged for each strain at each temperature. Statistical analyses were performed using these 65 strain-by-temperature means (13 strains × five temperatures).

Temperature-dependent growth (ΔOD_600_ after 16 h of incubation) was analyzed using linear regression and a linear mixed-effects model. Temperature, species group (*V. vulnificus*/*V. parahaemolyticus* PCR-positive versus negative for both species), and their interaction were included as fixed effects. Temperature was treated as a continuous variable, centered at 25°C and expressed in 5°C increments. Linear regression was used as an initial analysis. The mixed-effects model was used as the primary analysis, with isolate identity included as a random intercept to account for repeated observations from the same isolate across temperatures. Both analyses were based on individual isolate means calculated from three biological replicates at each temperature. Linear regression and mixed-effects modeling were performed using Python (statsmodels version 0.14.6), with guidance from statistical experts. The mixed-effects model was fitted using restricted maximum likelihood (REML). Fixed effects were assessed using approximate Wald tests, and 95% confidence intervals were calculated. Model assumptions were evaluated using residual plots. Group means, standard deviations, and standard errors were calculated from the individual isolate means.

For the three PCR-confirmed strains, changes in viable bacterial counts were calculated as log_10_(CFU_16h_/CFU_0h_) for each biological replicate. The log_10_ transformed fold changes were summarized as mean ± SD for each strain at each temperature and compared descriptively with the OD_600_ based growth results.

Predator suppression in BALO assays was evaluated by comparing OD_600_ values between BALO-treated cultures and their corresponding untreated controls for each *Vibrio* strain after 3 days of incubation. Differences were analyzed using Welch’s two-sample t-test (unequal variances) in Microsoft Excel. Comparisons were performed separately for each strain, without adjustment for multiple testing.

Data were presented as mean ± standard deviation (SD) or mean ± standard error (SE), as indicated in the figures and tables. Statistical significance was assessed at α = 0.05.

### 2.8. Data Availability

Summarized experimental data are presented in the manuscript and its supplemental materials. The underlying experimental data and sequence information will be made available in accordance with ASM’s data availability policy.

## 3. RESULTS

### 3.1. *Vibrio* Abundance in Gulf Oysters

Yellow and green colonies were observed on TCBS agar after 24 h of incubation (Figure 2). The mean concentration of presumptive *Vibrio* in the pooled oyster sample was estimated at 1.43 × 10^4^ CFU/g of oyster tissue.

**Figure 2.**
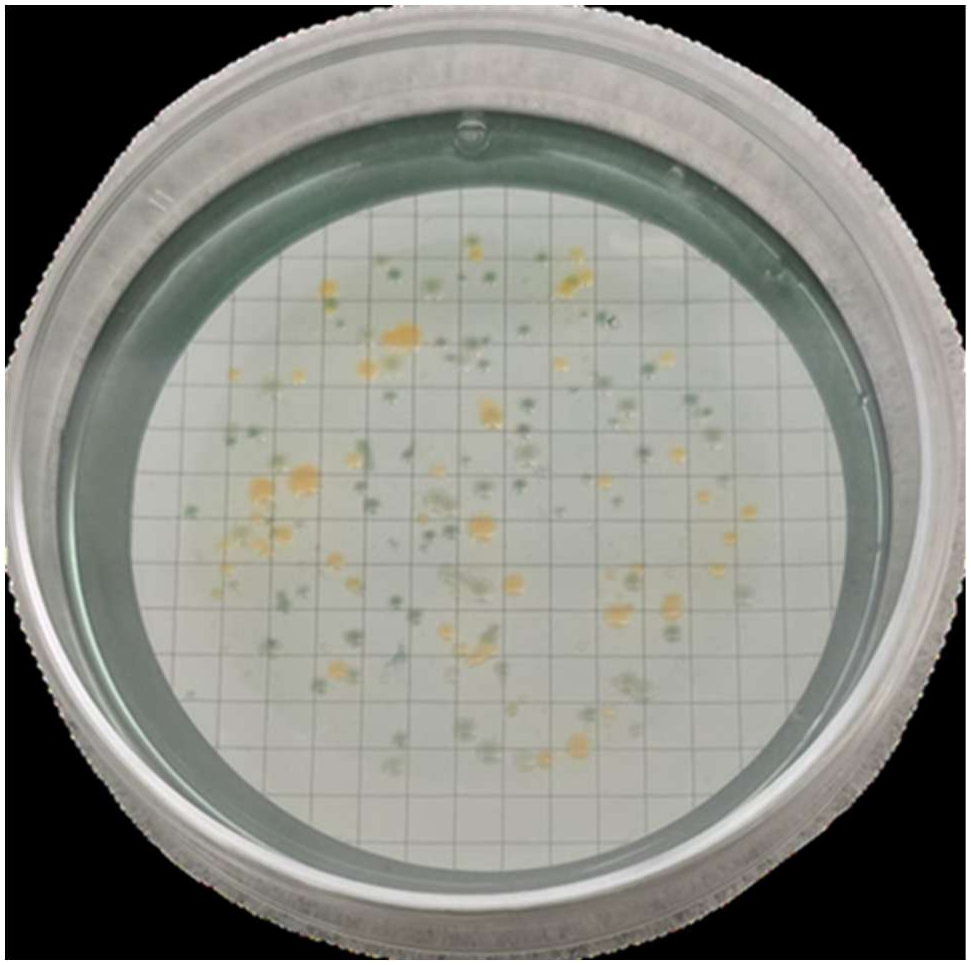
TCBS agar plates showing yellow and green presumptive *Vibrio* colonies used to estimate bacterial abundance in Gulf oyster samples.

### 3.2. *Vibrio* Species Composition and PCR Confirmation

A total of 54 presumptive *Vibrio* isolates were analyzed by 16S rRNA gene sequencing for preliminary species identification. Eight *Vibrio* species were identified, with *V. vulnificus* accounting for 39% of the isolates, followed by *V. harveyi* (30%). The remaining species each accounted for less than 15% of the isolates (Figure 3).

**Figure 3.**
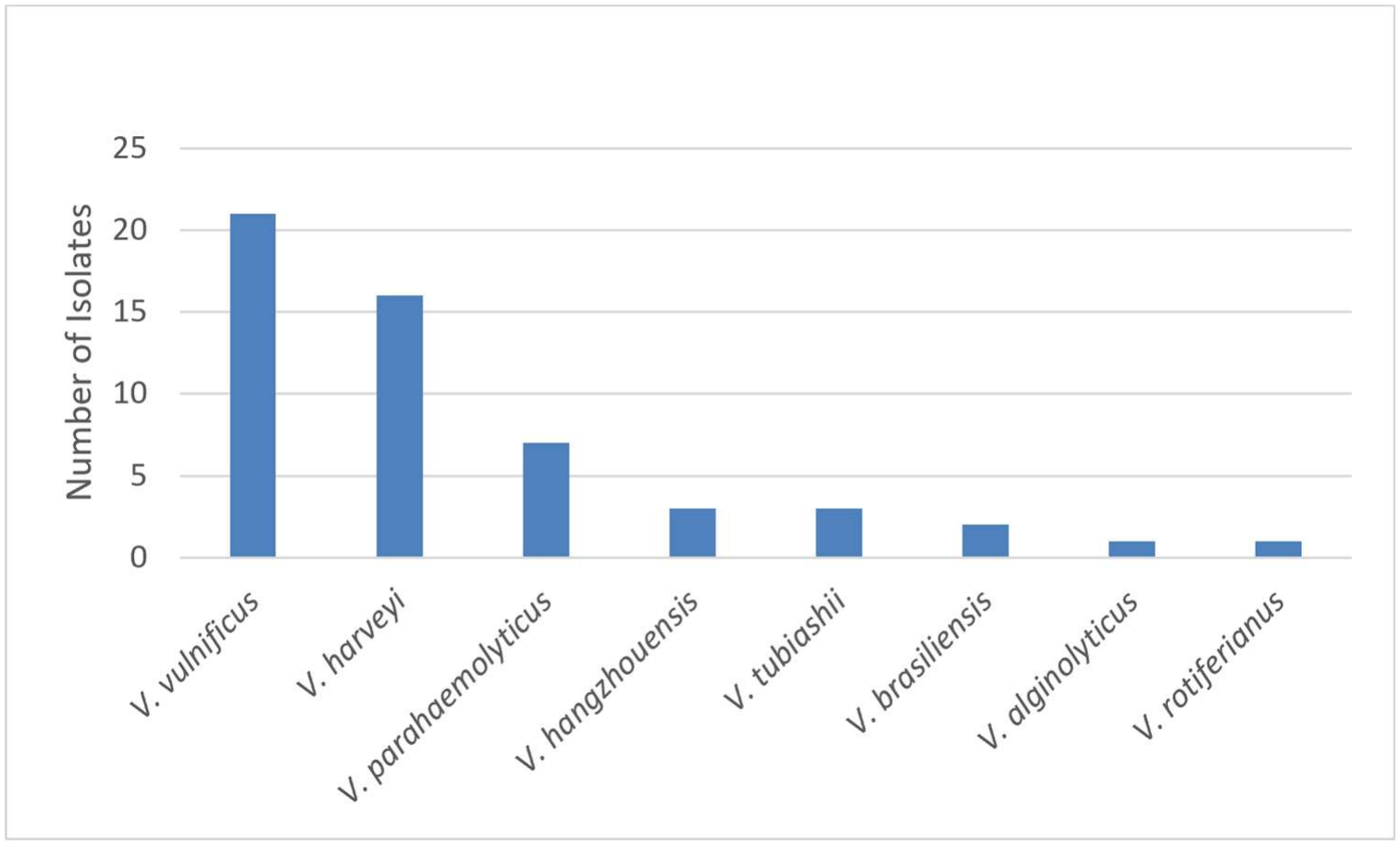
Species composition of 54 presumptive *Vibrio* isolates from Gulf oysters based on preliminary identification by 16S rRNA gene sequencing

Of the 54 isolates, 13 representative isolates were selected for further experiments. Species-specific PCR confirmed two *V. vulnificus* and three *V. parahaemolyticus* isolates, while the remaining eight were negative for both species (Table 1). The PCR results were consistent with the preliminary species identifications based on 16S rRNA gene sequencing, except for OM-34, which showed 99.57% sequence identity to *V. alginolyticus* but tested positive for *V. parahaemolyticus* by species-specific PCR. Based on the PCR result, OM-34 was identified as *V. parahaemolyticus* for subsequent experiments.

**Table 1.** Molecular identification of 13 oyster-associated *Vibrio* isolates selected for temperature-dependent growth and BALO predator-prey assaysᵃ.

| **Isolate ID** | **Closest matching type strain** | ***V. vulnificus* PCR** | ***V. parahaemolyticus* PCR** |
|---|---|---|---|
| OM-3 | *V. tubiashii* ATCC 19109<sup>T</sup> | − | − |
| OM-4 | *V. harveyi* ATCC 14126<sup>T</sup> | − | − |
| OM-5 | *V. harveyi* ATCC 14126<sup>T</sup> | − | − |
| OM-6<sup>b</sup> | *V. harveyi* ATCC 14126<sup>T</sup> | − | − |
| OM-8<sup>b</sup> | *V. parahaemolyticus* ATCC 17802<sup>T</sup> | − | + |
| OM-9<sup>b</sup> | *V. hangzhouensis* cn83<sup>T</sup> | − | − |
| OM-17<sup>b</sup> | *V. hangzhouensis* cn83<sup>T</sup> | − | − |
| OM-23<sup>b</sup> | *V. rotiferianus* CAIM 577<sup>T</sup> | − | − |
| OM-24<sup>b</sup> | *V. harveyi* ATCC 14126<sup>T</sup> | − | − |
| OM-25<sup>b</sup> | *V. vulnificus* ATCC 27562<sup>T</sup> | + | − |
| OM-28<sup>b</sup> | *V. vulnificus* ATCC 27562<sup>T</sup> | + | − |
| OM-34<sup>c</sup> | *V. alginolyticus* ATCC 17749<sup>T</sup> | − | + |
| OM-40 | *V. parahaemolyticus* ATCC 17802<sup>T</sup> | − | + |

### 3.3. Preliminary Growth Curve Analysis

Growth curves were generated individually for the 13 selected *Vibrio* isolates over 24 h at room temperature. The mean growth curve was calculated from the 13 individual curves (Figure 4). Based on the growth patterns, a 16 h incubation period was selected for the subsequent temperature-dependent growth experiments.

**Figure 4.**
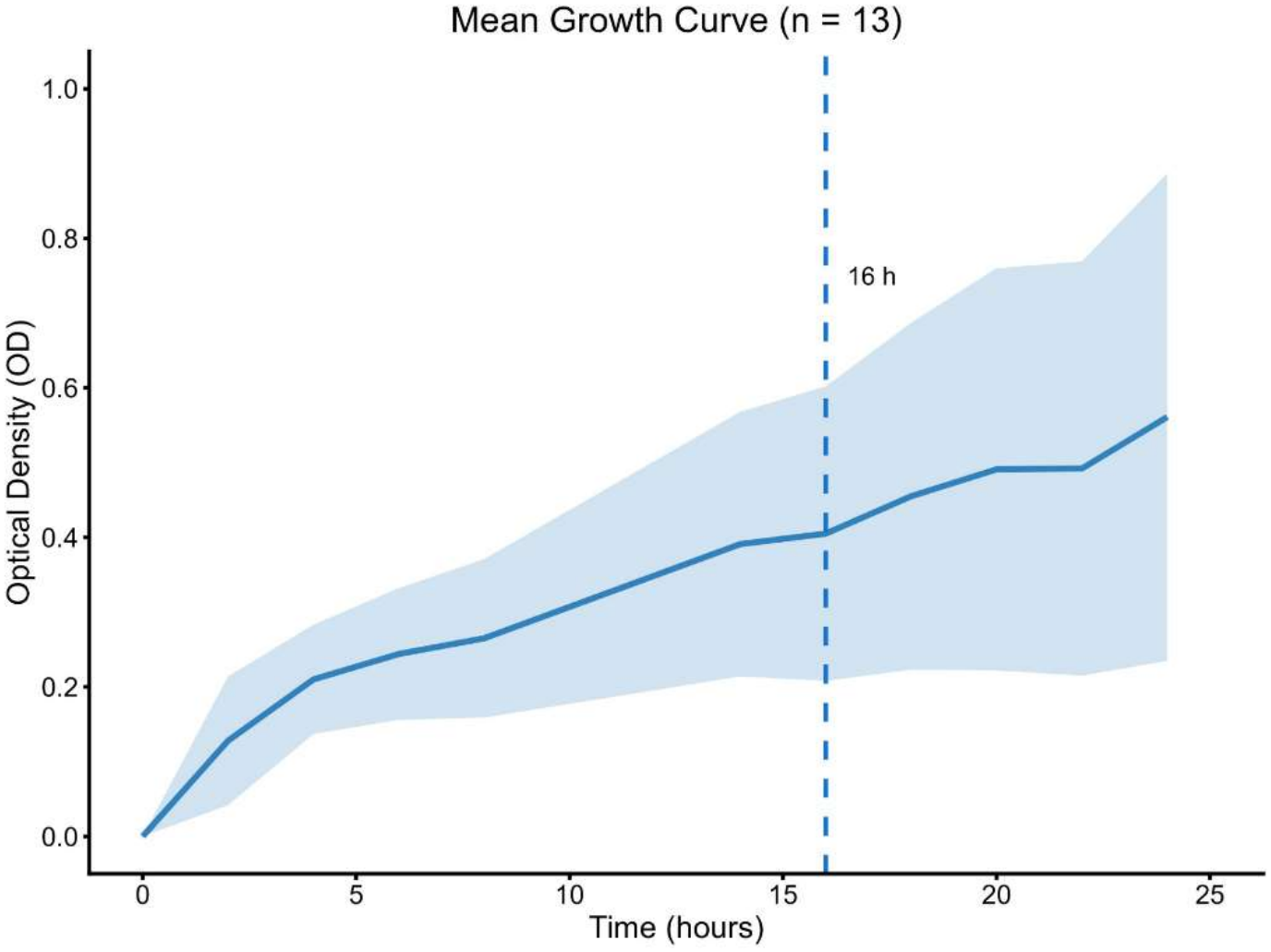
Mean growth curve of 13 oyster-associated *Vibrio* isolates incubated at room temperature for 24 h. The curve represents the mean of 13 individual strain growth curves, and the shaded region indicates ±SD among strains. The dashed line marks 16 h, which was the incubation period selected for subsequent thermal growth experiments.

### 3.4. Temperature-dependent growth of individual isolates and comparison between species groups (H1)

The 13 *Vibrio* isolates showed different growth responses across the 15–35 °C temperature gradient (Figure 5). Growth was relatively low at 15–20 °C, but differences among isolates became more apparent at 25–35 °C. Based on their changes in OD_600_ after 16 h of incubation at 35 °C, the isolates were divided into two groups: high growth (Group 1, ΔOD₆₀₀ > 0.9, n = 8) and low growth (Group 2, ΔOD_600_ < 0.4, n = 5). These groups were used to describe the observed growth patterns and were not statistically defined. All five PCR-confirmed *V. vulnificus* and *V. parahaemolyticus* isolates were in Group 1, although several isolates negative for both species also showed high growth. All four isolates preliminarily identified as *V. harveyi* were in Group 2.

**Figure 5.**
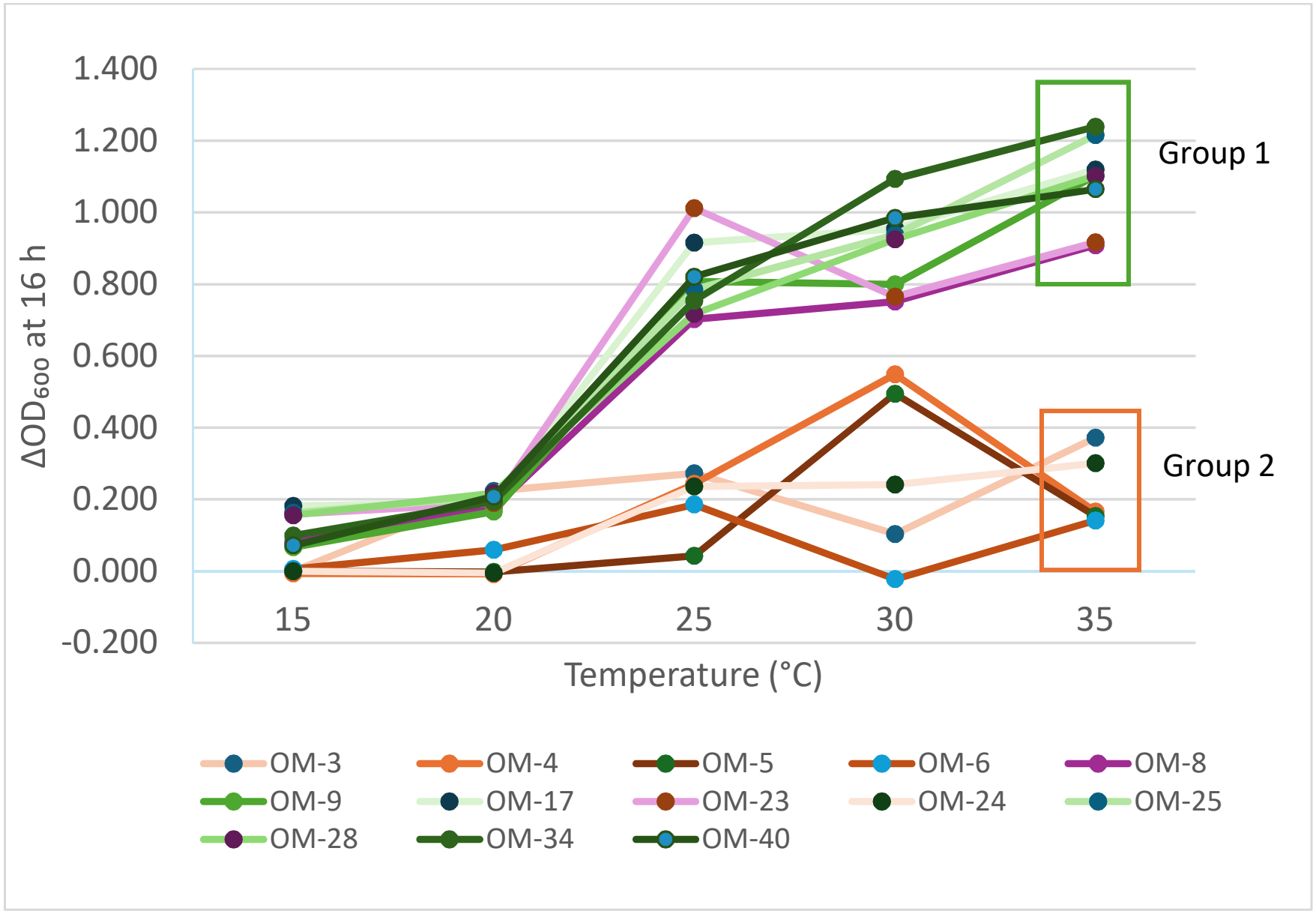
Temperature-dependent growth profiles of individual Gulf oyster *Vibrio* isolates (n = 13; 15-35 °C). Growth was measured as the change in optical density at 600 nm (ΔOD_600_) after 16 h of incubation. Each data point represents the mean of three biological replicates (n = 3). Error bars (±SD) were omitted for clarity. Group 1 and Group 2 represent isolates with high and low growth at 35 °C, respectively.

CFU measurements for three selected PCR-confirmed isolates (*V. vulnificus* OM-25 and OM-28 and *V. parahaemolyticus* OM-34) also showed greater growth at higher temperatures (Figure S1). At 15 °C, the mean log₁₀ fold changes ranged from 1.30 to 1.82, compared with 3.34 to 3.93 at 35 °C. OM-25 and OM-34 showed their highest mean log₁₀ fold changes at 35 °C, while OM-28 reached its highest value at 30 °C. These results were generally consistent with the OD_600_ measurements for these isolates.

When isolates were grouped according to species-specific PCR results, the five *V. vulnificus* and *V. parahaemolyticus* isolates showed greater mean growth than the eight isolates negative for both species across the temperature gradient (Figure 6). The difference between the two groups increased with temperature. At 35 °C, the mean ΔOD₆₀₀ of the *V. vulnificus* and *V. parahaemolyticus* group was approximately 2.1 times that of the PCR-negative group. Linear mixed-effects analysis showed a significant temperature × group interaction (β = 0.137 ΔOD₆₀₀ per 5 °C, 95% CI: 0.072–0.203, *P* < 0.001), indicating that the growth responses to increasing temperature differed significantly between the two groups.

**Figure 6.**
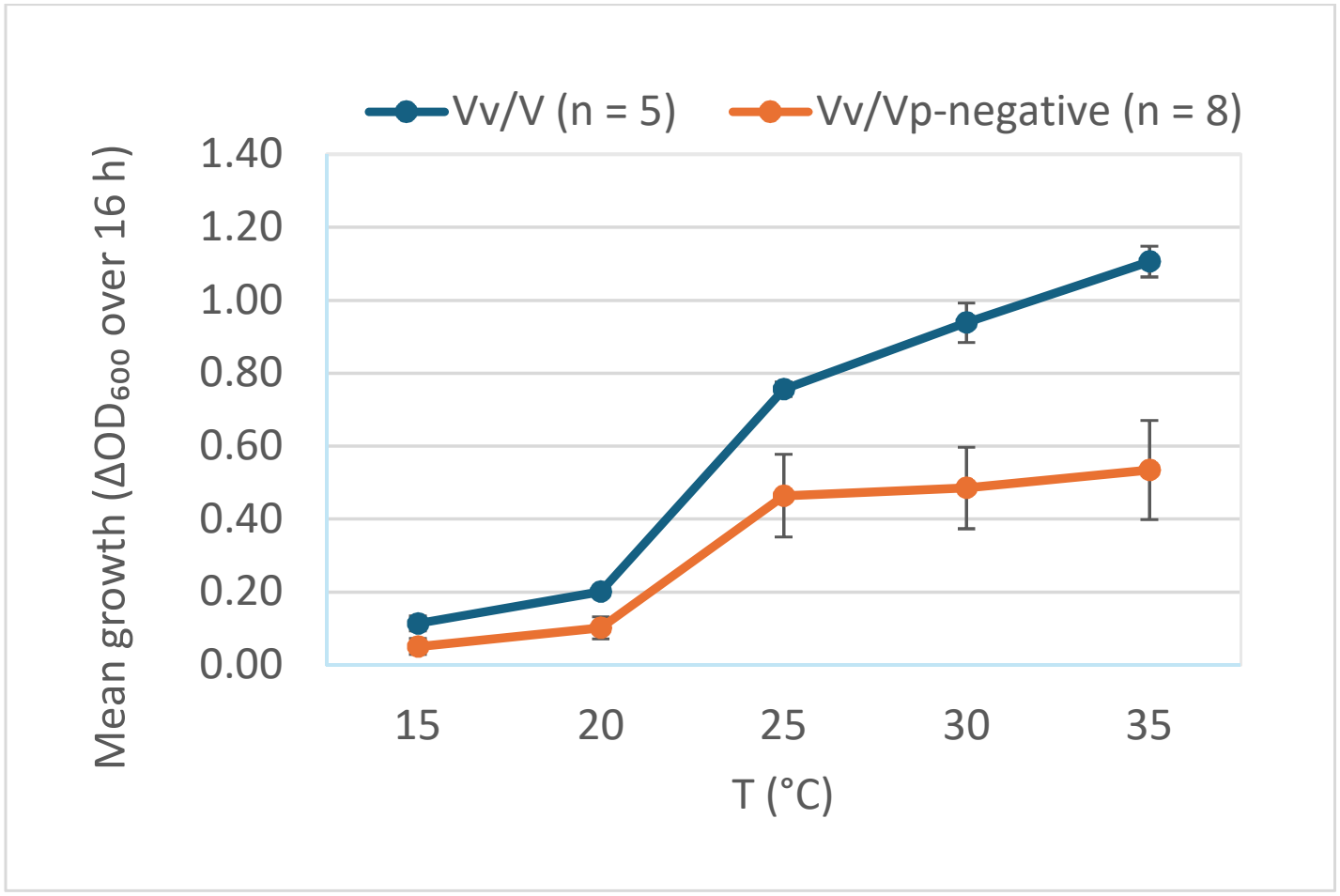
Temperature-dependent growth responses of Vibrio isolates grouped by species-specific PCR results (15–35 °C). Vv/Vp represents the five PCR-confirmed V. vulnificus and V. parahaemolyticus isolates; Vv/Vp-negative represents the eight isolates negative for both species-specific PCR assays. Points show mean ΔOD₆₀₀ after 16 h ± SE, calculated from individual isolate means (n = 5 and n = 8 isolates, respectively).

### 3.5. BALO treatment effects on individual isolates and comparison with untreated controls (H2)

Eight oyster-associated *Vibrio* isolates were tested with BALO strain Vp4 (Figure 7). After 3 days of incubation, BALO treatment significantly reduced OD_600_ in six of the eight isolates (75%; p < 0.01 for each), including the two *V. vulnificus* strains OM-25 and OM-28. The largest reduction was approximately 73% compared with the corresponding untreated control. The remaining two isolates, OM-9 and OM-6, showed smaller reductions that were not statistically significant.

**Figure 7.**
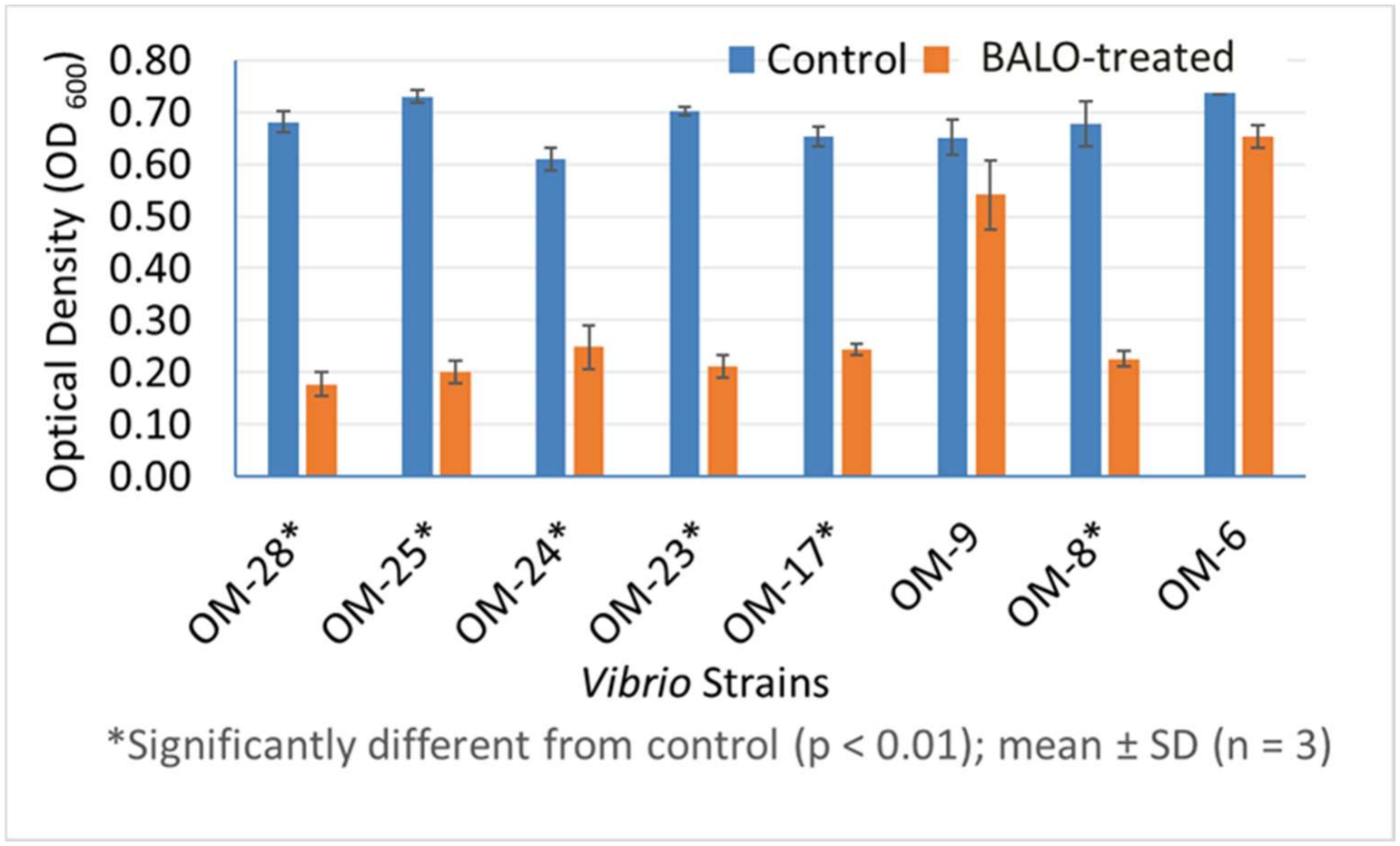
Effect of BALO strain Vp4 on the optical density of eight oyster-associated *Vibrio* isolates after 3 days of incubation. Bars represent mean OD_600_ ± SD from three independent biological cultures per treatment (n = 3). Asterisks indicate significant differences between BALO-treated cultures and their corresponding untreated controls (Welch’s two-sample t-test, p < 0.01).

## 4. DISCUSSION

### 4.1. *Vibrio* Abundance and Species Composition

The recovery of presumptive *Vibrio* from Gulf oysters collected in August 2025 is consistent with previous studies showing that *Vibrio* populations are common in oysters during warmer months. Johnson et al. (2010) found that *V. vulnificus* and *V. parahaemolyticus* abundance in oysters collected along the Mississippi Gulf Coast was associated with water temperature, with higher concentrations generally observed during warmer periods. Froelich and Noble (2016) also described the seasonal increase of pathogenic *Vibrio* in oysters and the importance of local environmental conditions. The abundance measured in the present study indicates that culturable *Vibrio* were present at substantial levels in the sampled oysters. However, because oysters were collected at one location during a single sampling period, seasonal changes in abundance could not be evaluated.

The predominance of isolates presumptively identified as *V. vulnificus* and *V. harveyi* reflects the species composition of the culturable isolates recovered in the present study. The relatively high proportion of isolates identified as *V. vulnificus* is of particular interest because of its importance in human infections associated with Gulf coastal waters and oysters. However, partial 16S rRNA gene sequencing may not reliably distinguish closely related *Vibrio* species, particularly those in the *V. harveyi* group (Cano-Gomez et al., 2011). This limitation may explain the discrepancy between the sequence-based identification and species-specific PCR result for OM-34. Species-specific PCR provided additional support for the identification of *V. vulnificus* and *V. parahaemolyticus*, whereas the identities of the other species remained preliminary. Together, the isolation and identification results provided a range of oyster-associated *Vibrio* isolates for examining differences in temperature-dependent growth and susceptibility to bacterial predation.

### 4.2. Temperature-Dependent Growth (H1)

The thermal growth experiments showed that oyster-associated *Vibrio* isolates differed in their responses to increasing temperature. Although all five PCR-confirmed *V. vulnificus* and *V. parahaemolyticus* isolates were in the high-growth group, several isolates negative for both species also showed high growth, indicating that strong growth at elevated temperatures was not limited to the two human-pathogenic species. At 35 °C, all five *V. vulnificus* and *V. parahaemolyticus* isolates had ΔOD₆₀₀ values above the mean of the group negative for both species, indicating that the observed difference was not driven by a single isolate with an unusually high OD value. The CFU measurements were generally consistent with stronger growth at warmer temperatures in the three selected PCR-confirmed isolates, although their responses were not exactly the same. These findings are consistent with H1 and suggest that increasing temperature may favor the growth of certain potentially pathogenic *Vibrio* isolates.

Previous studies have shown that *Vibrio* abundance in oysters generally increases with water temperature. In oysters from Mobile Bay, Alabama, DePaola et al. (2003) found that total *V. parahaemolyticus* abundance increased with temperature, while the proportion of potentially pathogenic strains followed a different pattern. Liu et al. (2016) reported variation in temperature-dependent growth among *V. parahaemolyticus* strains isolated from shrimp. Differences in growth characteristics may help explain the stronger thermal responses of the *V. vulnificus* and *V. parahaemolyticus* isolates in the present study. Chase and Harwood (2011) found differences in growth among *V. vulnificus* biotypes, while Correa Velez et al. (2023) reported variation among clinical and environmental strains of both species. Froelich and Noble (2016) emphasized the importance of location-specific studies because *Vibrio* abundance and behavior can vary among locations. However, studies comparing thermal growth responses among different *Vibrio* species isolated directly from Gulf oysters remain limited. The present study adds to this work by comparing individual isolates from Grand Isle under the same experimental conditions and examining whether their responses differ between species groups. Such variation may have ecological significance because warming could affect not only total *Vibrio* abundance but also the relative abundance of species associated with human disease.

Although all five PCR-confirmed isolates of *V. vulnificus* and *V. parahaemolyticus* showed relatively high growth at elevated temperatures, further studies incorporating a larger number of oyster-associated isolates are needed to determine how broadly the observed temperature-dependent growth patterns apply to these species.

### 4.3. BALO Predation (H2)

The BALO predator-prey experiments showed that the response to BALO strain Vp4 varied among the eight oyster-associated *Vibrio* isolates. Most strains showed significantly lower OD_600_ after BALO treatment, including both *V. vulnificus* strains OM-25 and OM-28. However, two isolates showed smaller reductions that were not statistically significant. These differences suggest that susceptibility to BALO predation may vary among *Vibrio* strains. The observed reductions, particularly in the two *V. vulnificus* isolates, are consistent with H2 and support the potential use of BALOs to suppress oyster-associated *Vibrio*.

Richards et al. (2012) reported declines in *V. vulnificus* and *V. parahaemolyticus* populations in natural seawater and oysters and identified naturally occurring predatory bacteria as potential contributors to these declines. Richards et al. (2023) found that most clinical *V. parahaemolyticus* strains tested were susceptible to *Halobacteriovorax* predation, although susceptibility varied among some predator-prey combinations. The present study also builds on previous research in which BALO strain Vp4 showed predatory activity against seven ciprofloxacin-resistant *Vibrio* isolates from seawater, and BALO treatment reduced mortality in oyster larvae challenged with pathogenic *Vibrio* (Qi, 2025). The current study extends this work by testing the same BALO strain against *Vibrio* isolated directly from adult Gulf oysters, including *V. vulnificus*. These findings further support the potential of BALOs for biological control of oyster-associated *Vibrio*.

One limitation of the BALO experiment is that OD_600_ measures culture turbidity rather than viable bacterial numbers (Stevenson et al., 2016). Further studies using viable cell counts and additional *Vibrio* isolates, as well as testing BALO activity at different temperatures and salinities and in living oysters, would help determine the effectiveness of this approach under natural conditions, where environmental factors and interactions with other microorganisms may affect predation (Bratanis et al., 2020). The observed suppression of multiple oyster-associated isolates, including *V. vulnificus*, provides a basis for further investigation of BALO-based biocontrol in Gulf oyster systems.

## 5. CONCLUSIONS

In this study, we tested whether increasing temperature favors the growth of *V. vulnificus* and *V. parahaemolyticus* strains isolated from Gulf oysters and whether BALOs could suppress oyster-associated *Vibrio*. The five PCR-confirmed *V. vulnificus* and *V. parahaemolyticus* strains showed a stronger growth response to increasing temperature than the group negative for both species, supporting H1 among the strains tested. BALO strain Vp4 significantly reduced OD_600_ in six of eight isolates, including both *V. vulnificus* strains, consistent with H2. By examining both thermal growth responses and BALO predation in bacteria isolated directly from Gulf oysters, this study connects two important questions related to seafood safety. These findings suggest that as coastal waters warm, differences in thermal growth among oyster-associated *Vibrio* strains could influence the relative abundance of species associated with human disease. Understanding these strain-level differences may be important for assessing future seafood safety risks, rather than relying on total *Vibrio* abundance alone. The results also support further investigation of BALOs as a potential biological control approach for reducing pathogenic *Vibrio* in Gulf oyster systems.

## Acknowledgments

We thank the Louisiana Sea Grant Oyster Research Laboratory at Grand Isle, Louisiana, for providing the oyster samples used in this study. We also thank the Louisiana State University Genomics Core Laboratory for providing sequencing services.

## SUPPLEMENTAL MATERIALS

**Table S1.**
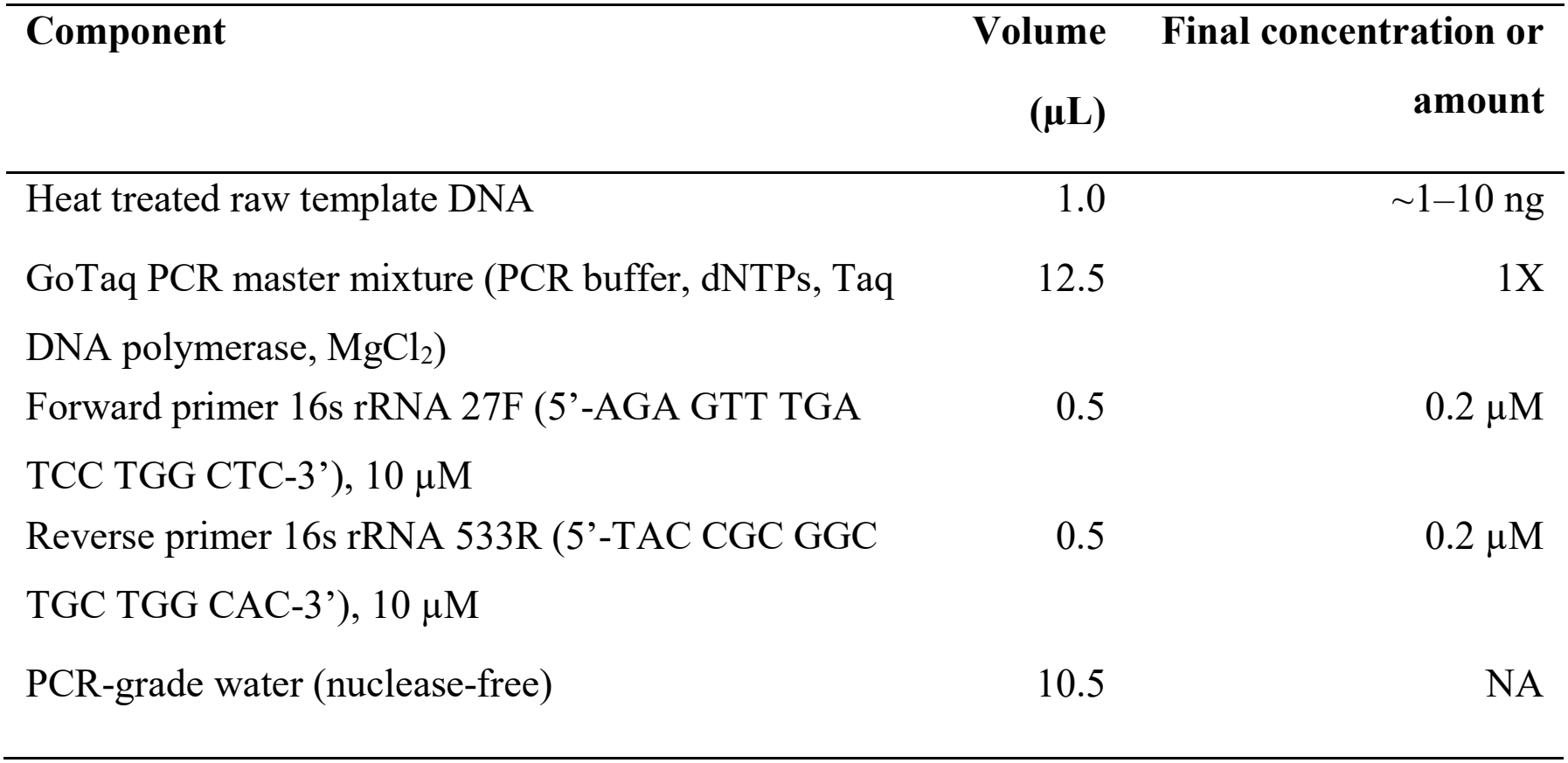
PCR reaction mixture for 16S rRNA gene amplification (total 25 µL)

**Table S2.** PCR cycling conditions for 16S rRNA gene amplification.

| **PCR step** | **Temperature (°C)** | **Duration (s)** |
|---|---|---|
| Initial denaturation | 94 | 180 |
| Amplification (25 cycles) |  |  |
| Denaturation | 94 | 30 |
| Annealing | 60 | 45 |
| Elongation | 72 | 35 |
| Final elongation | 72 | 300 |
| Hold | 4 | Until samples are removed (left in the thermocycler overnight) |

**Table S3.**
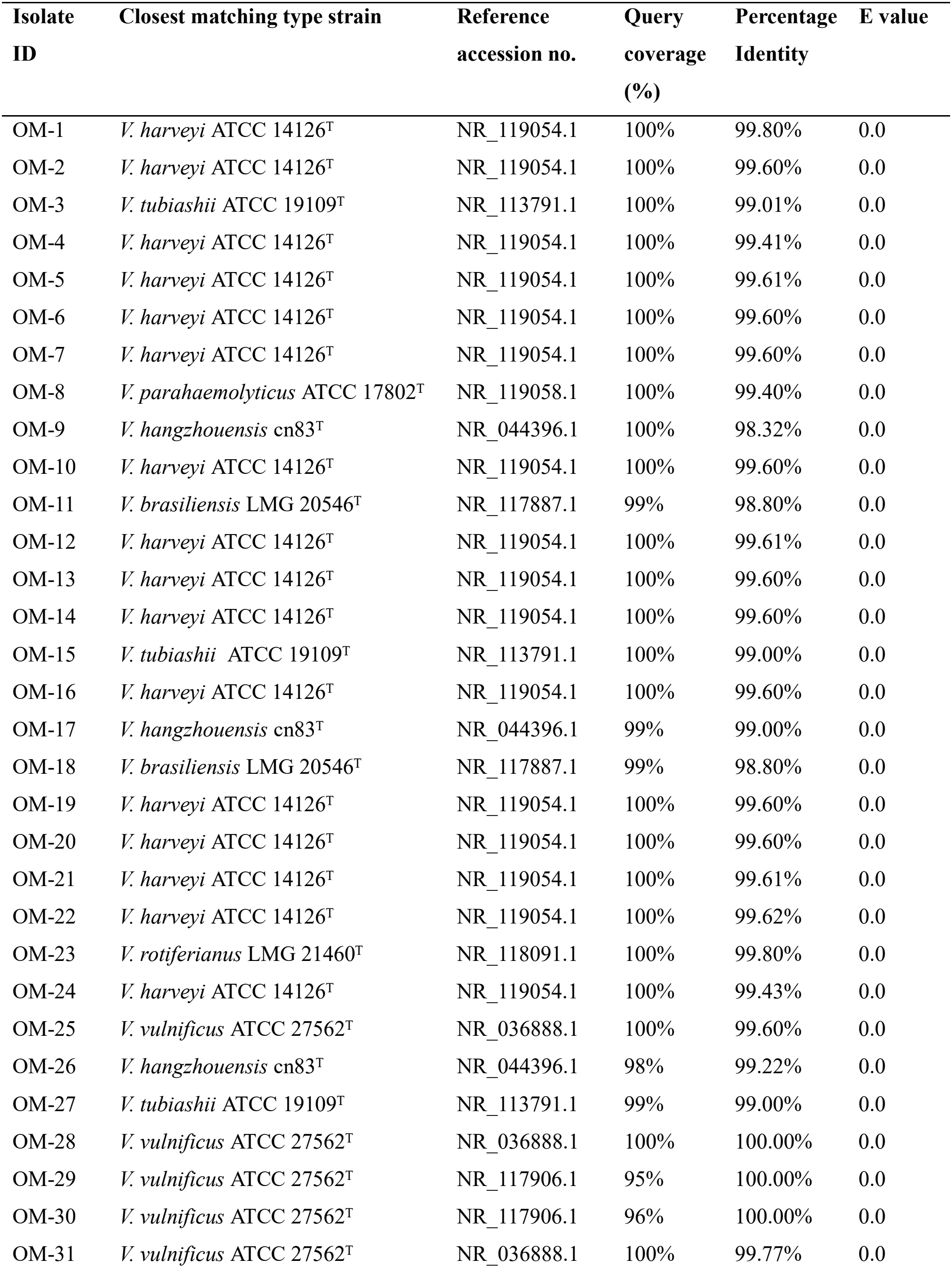
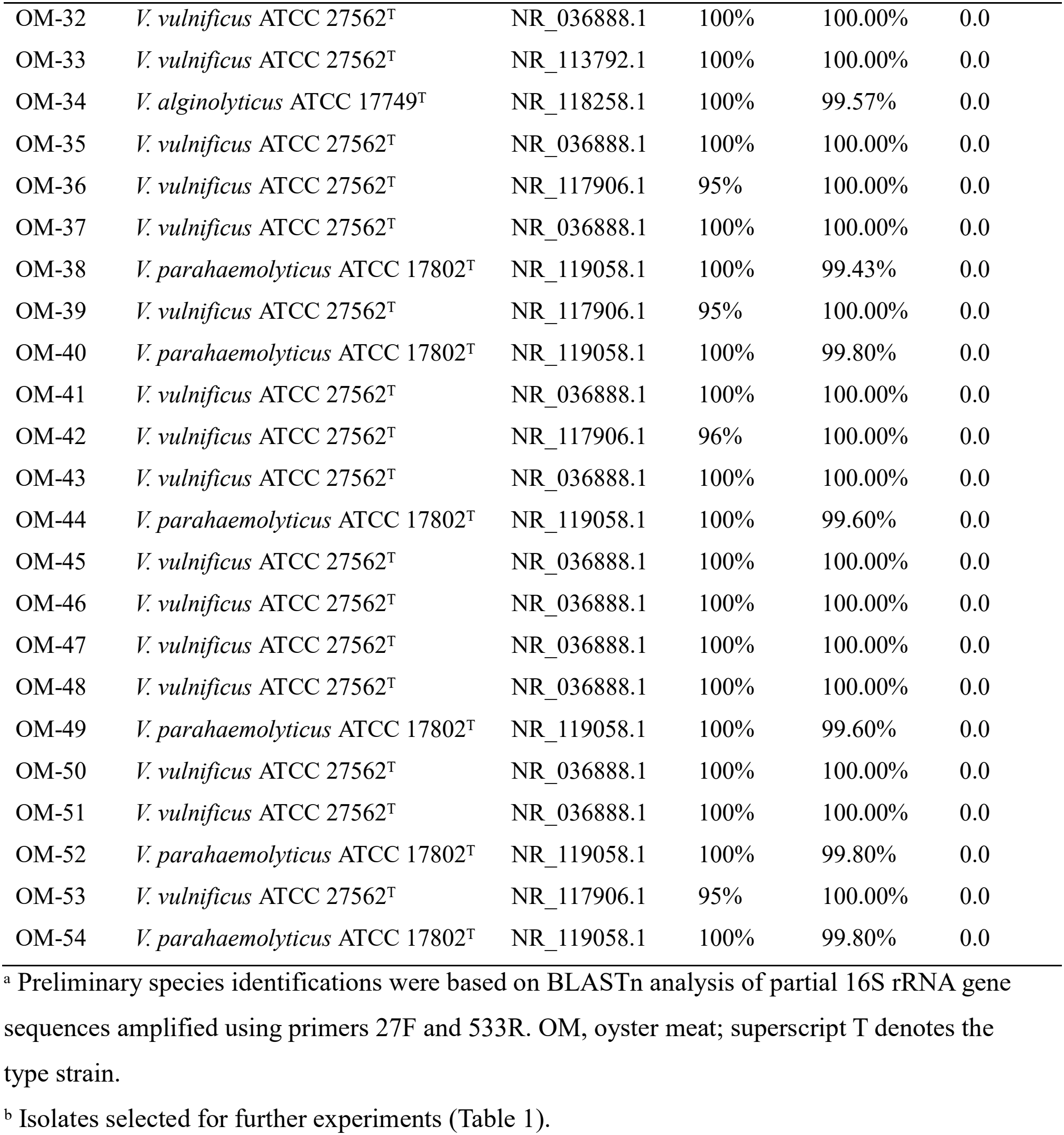
BLASTn analysis of partial 16S rRNA gene sequences of 54 presumptive *Vibrio* isolates recovered from adult oyster meatᵃ.

**Figure S1.**
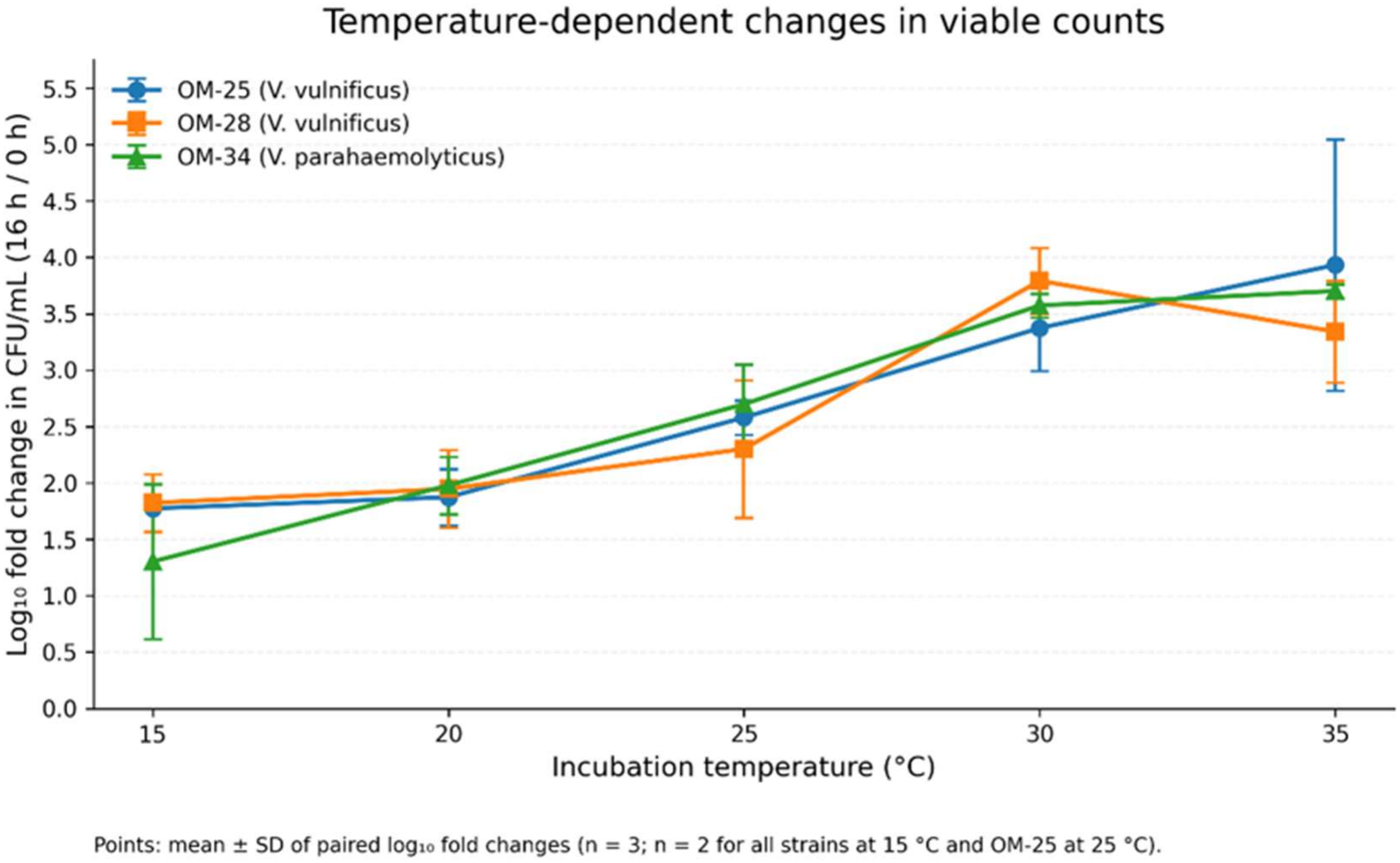
Temperature-dependent changes in viable bacterial counts of three oyster-associated *Vibrio* isolates after 16 h of incubation. Changes were calculated as log_10_(CFU_16h_/CFU_0h_). Points represent mean ± SD from three biological replicates (n = 3), except at 15 °C for all three strains and 25 °C for OM-25 (n = 2).

